# Enhancing Phytase Stability and Iron Availability with Chitosan-Phytase-Pectin Ternary Complexes

**DOI:** 10.64898/2026.12.11.773428

**Authors:** Waritsara Khongkomolsakul, Seline Camarena Arguelles, Eunhye Yang, Peilong Li, Annika Madler, Nicole U. Stoffel, Michael Bruce Zimmermann, Alireza Abbaspourrad

**Affiliations:** Department of Food Science, College of Agriculture & Life Sciences, Cornell University, Stocking Hall, Ithaca, New York, 14853, United States; Laboratory of Clinical Biopharmacy, Institute of Pharmaceutical Sciences, Department of Chemistry and Applied Biosciences, ETH Zurich, Schmelzbergstrasse 7, 8092 Zurich, Switzerland; Institute of Food, Nutrition and Health, Department of Health Sciences and Technology, ETH Zurich, Schmelzbergstrasse 7, 8092 Zurich, Switzerland

**Keywords:** Phytase, Chitosan, Pectin, pH shifting, Thermal stability, Gastric stability

## Abstract

Electrostatic complexation using oppositely charged polysaccharides is a strategy used to enhance enzyme stability during food processing and digestion. A ternary complex composed of phytase from *Aspergillus niger* (PhyA), chitosan (CS), and low-methoxyl pectin (LMP). The ternary complex was prepared using pH shifting combined with high-pressure homogenization (HPH) followed by spray drying. PhyA stability was evaluated following thermal treatment at 100 °C for 5 min and simulated gastric digestion. Three PhyA concentrations were evaluated, corresponding to low (2 mg ternary complex or 0.8 mg free PhyA per 10 mL), medium (5 mg ternary complex or 2 mg free PhyA per 10 mL), and high (10 mg ternary complex or 4 mg free PhyA per 10 mL). At the medium PhyA concentration, encapsulated PhyA showed the best retention of enzyme activity with approximately 93% relative activity compared with 44% for free PhyA under similar treatment conditions. At the same PhyA concentration, free iron-ions in the supernatant reached approximately 44%, compared with 35% for free PhyA and 18% for the no-PhyA control. The ternary complex preserved phytase activity following thermal processing and gastric digestion while improving iron solubility in phytate-containing food systems.

**Graphical Abstract:** 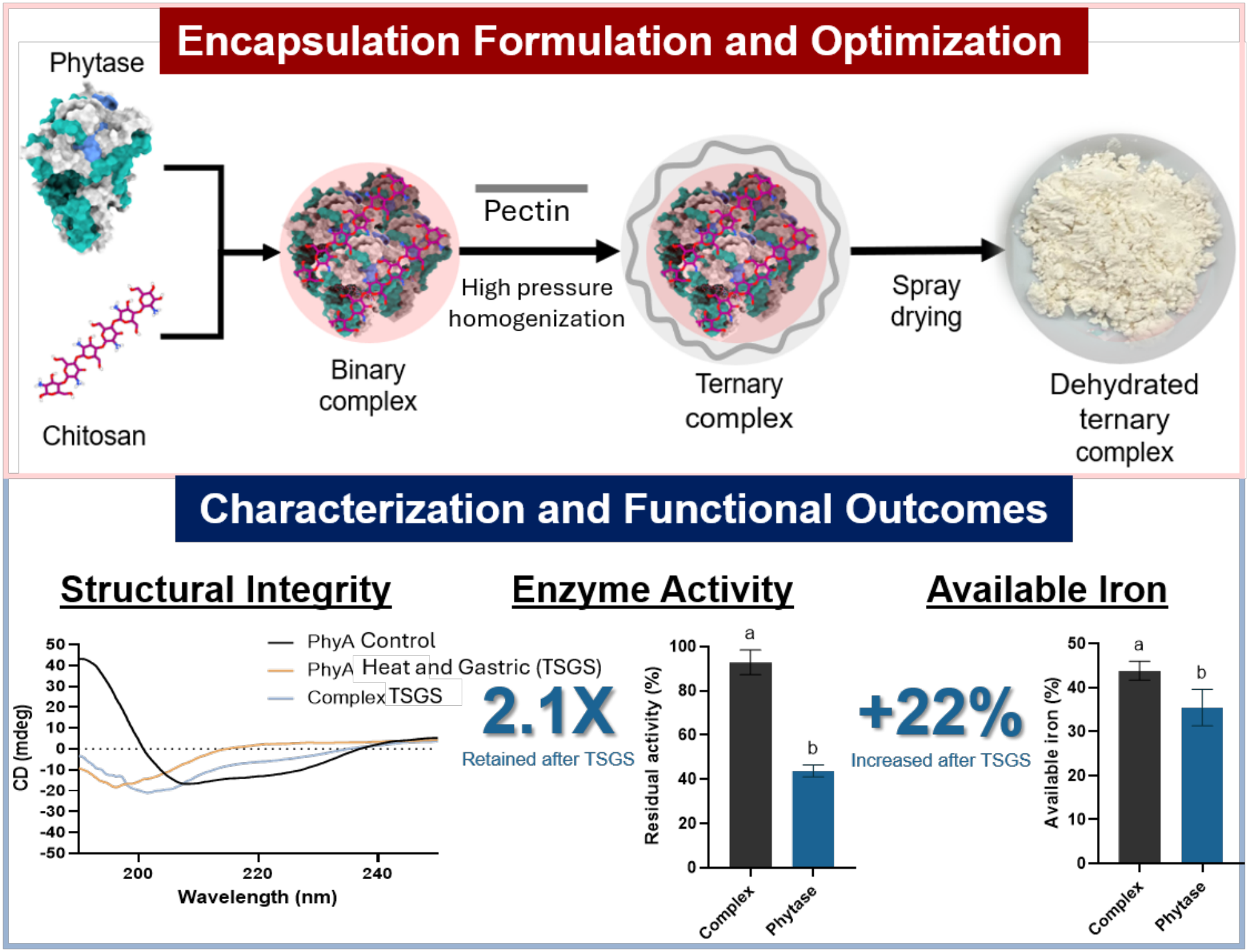

**Highlights:**

- A spray-dried phytase–chitosan–pectin ternary complex was developed for enzyme delivery
- Encapsulation preserved phytase secondary structure after heat and gastric stress
- At 0.2 mg/mL phytase, encapsulation increased residual activity by 2.1-fold
- Ternary complex increased available iron ions in phytate-rich solutions by 22% after heat and gastric stress

## 1. Introduction

Cereals and legumes, staples of many plant-based diets, contain phytic acid, a phosphorus-storage compound (Lei & Porres, 2003). Phytic acid can bind essential minerals such as non-heme iron to form poorly soluble iron-phytate complexes, limiting its absorption in humans and potentially contributing to anemia caused by iron deficiency. Non-heme iron, including iron supplied through supplementation and food fortification, is generally less readily absorbed than heme iron and is more susceptible to the food matrix and each individual person’s iron status (Lazrak et al., 2021; Stoffel et al., 2019). Humans lack sufficient endogenous phytase to effectively hydrolyze phytate, allowing phytate to act as a micronutrient absorption inhibitor (Gibson et al., 2018; Hurrell et al., 2003). Human studies have confirmed this effect, showing that reducing phytate in cereal-based foods can improve iron absorption. For example, phytase treatment of fonio porridge increased iron absorption in West African women, and phytate degradation during tef injera fermentation also improved iron absorption in young women in Switzerland (Herter-Aeberli et al., 2020; Koréissi-Dembélé et al., 2013). Phytic acid is hydrolyzed by phytase found in *Aspergillus niger* (PhyA); the hydrolysis of phytic acid reduces its ability to absorb iron, leaving more iron to be absorbed by the intestinal tract. However, the use of PhyA in foods remains challenging; its activity decreases after thermal processing and gastric digestion (Wang et al., 2004). One effective strategy gaining traction is enzyme immobilization, which involves physically confining or attaching enzymes to a matrix while preserving their catalytic activity. This approach not only enhances enzyme stability but also facilitates continuous processing, thereby reducing overall costs.

Enzymes can be immobilized by adsorption onto solid supports such as silica, cellulose, or activated carbon, encapsulation in semipermeable membranes, entrapment within polymeric networks, and cross-linking using multifunctional agents (Farjami & Madadlou, 2017; Perry & McClements, 2020). Complex coacervation, which combines both physical and chemical strategies by using oppositely charged biopolymers to encapsulate enzymes, is another option. Complex coacervation has been shown to reduce aggregation and denaturation under harsh conditions (Turgeon et al., 2007). Driven by a reduction of the overall surface charge to zero, this method uses liquid-liquid phase separation, minimizing repulsion and promoting aggregation and ultimately leading to encapsulation (Matalanis et al., 2010). Food-compatible polysaccharides, such as pectin and chitosan, are attractive encapsulants because of their sustainability, cost-effectiveness, and biocompatibility, and have generally recognized as safe (GRAS) status.

Chitosan (CS) from *Aspergillus niger* is a cationic biopolymer with a pKa between 6 and 7. It has been investigated as a carrier for improving the stability of encapsulated bioactive compounds such as amylase, lipase, protease, and phytase (Amid et al., 2014; Busto et al., 2022; Khongkomolsakul et al., 2025; Tang et al., 2007). Chitosan-based nanocarriers, including nanoparticles and nanohydrogels, have also been developed to protect bioactive compounds such as polyphenols, carotenoids, and vitamins against processing and environmental stresses (Akbari-Alavijeh et al., 2020). Pectin, in contrast, is an anionic polysaccharide rich in galacturonic acid. Low-methoxyl pectin (LMP) has a relatively high charge density and has shown potential to improve the thermal and gastrointestinal stability of encapsulated compounds such as lactoferrin and iron(II) sulfate (Noack et al., 2025). The opposite charges of chitosan and LMP provide a basis for forming a polysaccharide complex around PhyA. Previous studies have demonstrated improved phytase thermal stability through polysaccharide-based immobilization, which would be advantageous for food applications (E. Yang et al., 2026; J.-C. Yang et al., 2020). However, less attention has been given to whether improved phytase stability through polysaccharide immobilization would increase mineral absorption at food-relevant processing temperatures and in gastric conditions.

Our hypothesis is that a ternary system combining complex polysaccharides will sufficiently protect PhyA from thermal and gastric denaturation and deactivation. To test this hypothesis, a ternary immobilization system was developed using high-pressure homogenization, then spray drying to improve PhyA stability. A food-oriented processing model was then established such that the samples were heated at 100 °C for 5 min to replicate porridge preparation. After heating, the samples were then subjected to simulated gastric digestion. The formation and spray-drying conditions of the ternary complex were optimized, and then the complex’s physicochemical and structural properties were studied. Finally, the thermal and simulated gastric stability were evaluated to determine both the extent of enzyme protection and its impact on iron solubility.

## 2. Materials and methods

### 2.1. Materials

Phytase from *Aspergillus niger* (PhyA), chitosan (CS) from *Aspergillus niger* (MW 300 kDa, >98% deacetylation), and low methoxyl pectin (LMP) (GENU® pectin type LM 12 CG-Z 35% DE, LMP) were provided by DSM-Firmenich (Heerlen, Netherlands), Sarchem Laboratories (Farmingdale, NJ, US), and CP Kelco (Lille Skensved, Denmark), respectively. Whole grain maize flour was purchased from Bob’s Red Mill (Milwaukie, OR, US). Iron(II) sulfate heptahydrate, pepsin from porcine gastric mucosa (specified activity: ≥ 250 units/mg solid), sodium hydroxide, and sodium bicarbonate were obtained from Sigma-Aldrich (St. Louis, MO, USA), and iron(II) sulfate heptahydrate from Riedel-de Haën (Seelze, Lower Saxony, Germany). Iron(II) fumarate, sub-boiled hydrochloric acid (32 v/v%), sub-boiled nitric acid (65 v/v%), and Milli-Q water (≥18.2 M*Ω* ⋅cm) were provided by the Clinical Biopharmacy Laboratory at ETH Zürich (Zürich, Canton of Zürich, Switzerland). Non-metal tubes 15mL were acquired from Thermo Fisher Scientific (Waltham, MA, US).

### 2.2. Ternary complex formation and optimization

#### 2.2.1. Preparation of ternary complexes

The various ternary complex formulations were prepared from stock solutions of CS (40.0 mg/mL, pH 2.0), PhyA (256 mg/mL, pH 7), and LMP (16.0 mg/mL, pH 7.0). Each formulation was designated by its total solids concentration (w/v%) and initial PhyA loading capacity, respectively. The total solids concentration (%, w/v) is calculated from the combined dry mass of CS, PhyA, and LMP divided by the final volume of the ternary complex dispersion, while PhyA loading was calculated using **Eq.1.** The volumes of each stock solution, with all formulations expressed on a final volume basis of 200 mL, are shown in Table 1. The designated volumes of CS stock, PhyA stock, and Milli-Q water were combined and stirred for 30 min at room temperature (∼25 ℃). The pH was then adjusted to 7.0 using 5 M NaOH, and the solutions were stirred for an additional 30 min to form the CS–PhyA binary complex. The CS–PhyA binary complex was then slowly added to a premixed solution of the LMP stock solution at pH 7, followed by the addition of enough Milli-Q water to achieve a final volume of 200 mL. This solution was then stirred for 30 min to form the ternary complex. To create uniform particle sizes, the ternary complex was then subjected to high-pressure homogenization (HPH) at 138 MPa for one cycle or until the target particle size reached ∼4 µm. The ternary complex solution was then dehydrated using an Armfield SD-Basic spray dryer with an inlet temperature of 170 °C and an outlet temperature of 70 °C. The resulting white powder was collected for further characterization.

**Table 1.** Formulation volumes for preparation of ternary complexes at different total solids concentrations and theoretical PhyA % loading levels.

| **Formulation<br>Total solids (PhyA %)** | **CS stock (mL)** | **PhyA stock (mL)** | **Milli-Q water, binary (mL)** | **LMP stock (mL)** | **Milli-Q water, ternary (mL)** |
|---|---|---|---|---|---|
| **1.2 (30%)** | 32.0 | 2.8 | 15.2 | 25.0 | **125** |
| **1.2 (42%)** | 25.1 | 3.9 | 21.1 | 25.0 | **125** |
| **1.2 (50%)** | 20.1 | 4.6 | 25.3 | 25.0 | **125** |
| **2.4 (30%)** | 64.0 | 5.6 | 30.4 | 50.0 | 50.0 |
| **2.4 (42%)** | 50.1 | 7.8 | 42.1 | 50.0 | 50.0 |
| **2.4 (50%)** | 40.1 | 9.4 | 50.5 | 50.0 | 50.0 |
| **2.6 (40%)** | 56.3 | 8.1 | 35.6 | 54.4 | 45.6 |
| **3.0 (70%)** | 20.0 | 16.4 | 63.6 | 62.5 | 37.5 |

#### 2.2.2. Optimization parameters: Yield and loading capacity

Initial PhyA loading capacity was used as a second formulation parameter and was calculated using the following equation (**Eq.1**):

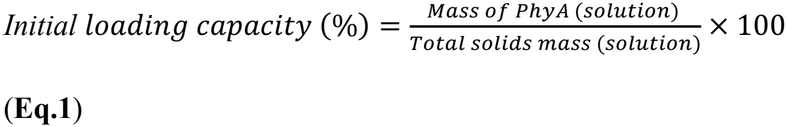

Spray-drying yield was used as a formulation optimization parameter and was calculated using the following equation (**Eq.2**):

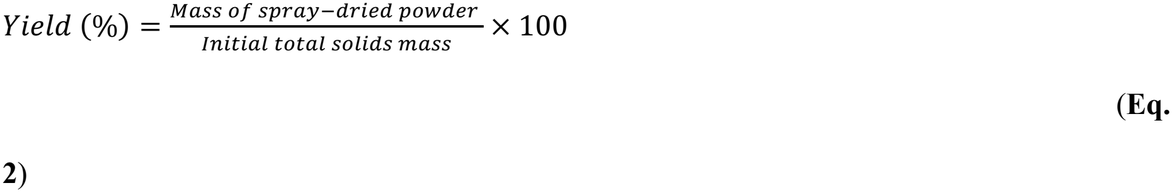

### 2.3. Quantification of PhyA activity

PhyA activity was quantified by measuring inorganic phosphate released from sodium phytate under controlled conditions, in accordance with a method outlined in a previous study (E. Yang et al., 2024). Briefly, sodium phytate was used as the substrate (100 µL, 0.44 mM) in sodium acetate buffer pH 5.0, (0.1 M). A redispersed ternary-complex powder suspension (in 150 µL DI water) was then added to the substrate. The ternary complex powder concentration was adjusted such that the PhyA concentration matched the PhyA concentration of the control. The mixture was then incubated in a water bath at 50 °C for 30 min. The reaction was terminated by adding a trichloroacetic acid (TCA) solution (400 μL, 15 w/v%). After termination, the solution was centrifuged at 8000*g* for 10 min, and the supernatant was collected. Released phosphate was quantified using a modified molybdenum blue assay. Briefly, the supernatant (10.0 μL) was mixed with 100 μL of the color reagent (10 w/v% ascorbic acid: 2.5 w/v% ammonium molybdate: 1 M sulfuric acid at a ratio of 1:1:3 (v/v/v)) and 90 μL of distilled water. The mixture was incubated at 50 °C for 15 min in a water bath. The absorbance was measured at 820 nm using a plate reader (Molecular Devices SpectraMax iD5, San Jose, CA, USA). The resulting absorbance was used to calculate PhyA activity, which was subsequently expressed as thermal stability or residual activity.

#### 2.3.1. Thermal Stability Testing

The PhyA activity assay was used to assess enzyme activity after heat treatment at 100 °C for 5 min. This condition is hereafter referred to as the thermal stability test (TS). The PhyA concentration was the same between the control (unencapsulated PhyA) and the ternary complex. Protein content was monitored and assessed using the Pierce™ Rapid Gold BCA (bicinchoninic acid) protein assay kit, as described in a previous study (Khongkomolsakul et al., 2025). The thermal stability activity data were measured using the following equation (**Eq.3**):

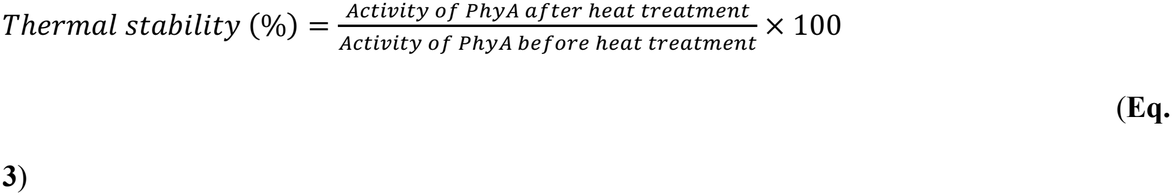

#### 2.3.2. Gastric Stability Testing

To evaluate the protective effect of encapsulation against sequential thermal and gastric stresses, free PhyA and the ternary complex dispersions were first subjected to thermal stability treatment (TS) at 100 °C for 5 min. Followed by the gastric stability test (GS). The GS used pepsin from porcine gastric mucosa (2500 U/mg) in simulated gastric fluid (SGF) in a 0.1 M KCl–HCl buffer at pH 3.0 and at a 1:1 (v/v) ratio. The mixtures were subsequently incubated at 37 °C for 2 h to simulate gastric digestion (Brodkorb et al., 2019). Residual PhyA activity retained after the sequential thermal and gastric treatments was calculated using the following equation (**Eq.4**):

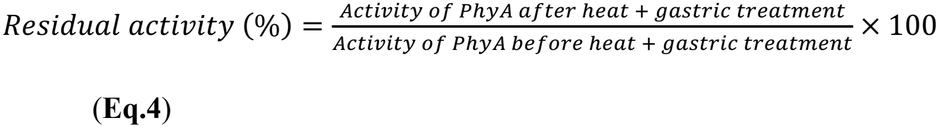

### 2.4. Ternary Complex characterization

#### 2.4.1. Zeta potential and particle size

The zeta potential and average particle size of the sample solutions were measured using the Zetasizer Nano-ZS (Nano S, Malvern Instruments, Worcestershire, UK). Zeta potential measurements were done using disposable folded capillary cells. The settings used the Smoluchowski model, with conductivity automatically assessed by the software at 150 V. For particle size measurements, a 1-cm path-length cuvette was used at a wavelength of 633 nm, a backscattering angle of 173°, and a temperature of 25 °C. The refractive index of the dispersant was set to 1.33, corresponding to water, while the refractive index of the material was set to 1.45, which is characteristic of protein and polysaccharide complexes.

#### 2.4.2. Confocal laser scanning microscopy (CLSM)

Fluorescein 5(6)-isothiocyanate (FITC) and Rhodamine B isothiocyanate (RITC) served as fluorescence probes to visualize the microstructure. PhyA was dissolved in pH 7.4 HEPES buffer at 0.26 g/mL and reacted with 20 mg FITC for 1 h at room temperature in the dark, allowing the isothiocyanate group to covalently bind to the protein’s lysine residues. The FITC–PhyA solution was dialyzed overnight at 4 °C (10–12 kDa MWCO) against deionized water to remove unreacted dye. In parallel, chitosan (3.1 g) was dissolved in a pH 2 KCl–HCl buffer (0.04 g/mL), and the pH was adjusted to ∼pH 7.5 with 1 M NaOH for labeling, and reacted with 50 mg RITC for 4 h in the dark to form thiourea linkages with primary amines (Li et al., 2021). After overnight dialysis at 4 °C, the pH of the RITC–chitosan solution was adjusted with 1 M HCl to pH 2 to restore solubility. Both FITC–enzyme and RITC–chitosan were stored protected from light for subsequent complexation experiments. FITC/RITC-labeled ternary complex powder was captured using a CLSM (i880, Carl Zeiss, Göttingen, Germany), with excitation and emission wavelengths set at 488 and 522 nm for FITC and 550 and 580 nm for RITC.

#### 2.4.3. Scanning electron microscopy (SEM)

The particle size and morphology of the ternary complex spray-dried powder were examined using a Zeiss Gemini 500 Scanning Electron Microscope (SEM) (Jena, Germany) with the same settings as those in the prior study (Khongkomolsakul et al., 2025).

#### 2.4.4. Circular dichroism

Circular dichroism (CD) measurements were done in triplicate for all samples using a JASCO-1500 spectrometer (Easton, MD, USA) equipped with a 1-cm path-length quartz cell. The thermally treated samples, along with those subjected to both heat and gastric treatment, underwent pre-treatment following the same conditions used in the phytase activity assay. CD spectra were recorded to assess protein secondary structure by measuring wavelengths ranging from 190 to 300 nm, with a resolution of 1 nm at each interval and a scan speed of 30 nm/min. The resulting CD spectra were analyzed using Dichroweb.

#### 2.4.5. Intrinsic fluorescence spectroscopy

To assess the structural changes of PhyA and its complexes under various treatments, intrinsic fluorescence spectra were recorded. Samples included free PhyA and the ternary complex without treatment, after heat treatment, and after combined heat and gastric treatment, together with the relevant pepsin-containing control. Measurements were conducted using a Shimadzu RF-6000 spectrofluorophotometer (Shimadzu Corporation, Kyoto, Japan) with control via the LabSolutions RF software. The samples were placed in a quartz cuvette with a 1-cm path length, and the instrument was operated in emission scan mode. The excitation wavelength was set at 295.0 nm to specifically target tryptophan residues, with emission spectra collected from 310.0 to 500.0 nm and a data interval of 0.5 nm. Both excitation and emission slit bandwidths were fixed at 10.0 nm, using a xenon arc lamp as the excitation source. The scan speed was maintained at 2000 nm/min, and the instrument automatically adjusted sensitivity. All measurements were performed at room temperature, and the cuvette holder was thoroughly cleaned with deionized water before each measurement to prevent cross-contamination.

### 2.5. Gastric Phase and Iron Solubility

#### 2.5.1. Gastric Phase and Iron(II) Stock Solutions

Pepsin (4.8 g) was dissolved in 25.5 g of 0.1 M HCl under magnetic stirring until completely dissolved. To prepare the FeSO₄ stock solution for the porridge experiments, 107 mg (0.385 mmol) of FeSO₄·7H₂O was dissolved in 50 mL ultrapure water and acidified with 50 μL of 32 v/v% HCl to achieve a pH of 2.0.

#### 2.5.2. Maize porridge preparation

Each experimental run consisted of three conditions with four replicates per condition: low (2 mg ternary complex or 0.8 mg free PhyA per 10 mL), medium (5 mg ternary complex or 2 mg free PhyA per 10 mL), and high (10 mg ternary complex or 4 mg free PhyA per 10 mL). One condition in each run was the control (no PhyA). Maize flour (40 g) was dispersed in 100 g of Milli-Q water, followed by the addition of 12 mL of FeSO₄ stock solution. The appropriate amount of free or encapsulated PhyA was then added according to the respective experimental condition. Subsequently, 460 g of boiling Milli-Q water was added, and the resulting porridge mixture was boiled for 10 min. Upon cooling to room temperature, the mixture was weighed and reconstituted with sufficient water to replace any lost during the cooking process. After replenishing the lost water, the porridge samples were brought to pH 2.0 under continuous stirring with a magnetic stirrer using 6 M HCl in preparation for the simulated gastric phase.

#### 2.5.3. Iron Solubility

Porridge samples (45.0 g) were placed into individual 100 mL Erlenmeyer flasks. To initiate the GS, 1.5 mL of the pepsin solution (≥ 60,000 units) was added to each flask. Flasks were covered with perforated Parafilm and incubated in a shaking water bath at 37 °C for 2 h. After incubation, 2.0 mL aliquots of the samples were placed in Eppendorf tubes and centrifuged at 9391*g* for 10 min. A 300 μL sample of the supernatants was collected under a fume hood and placed into 15 mL metal-free tubes, and 250 µl of HNO_3_ 65% added. The concentration of iron ions in the supernatants was determined by quadrupole inductively coupled plasma mass spectrometry (Q-ICP-MS; iCAP RQ, Thermo Fisher Scientific, Bremen, Germany).

### 2.6. Statistical analysis

Data are presented as mean ± standard deviation (SD) from three independent experimental replicates (n = 3), unless otherwise stated. For experiments comparing multiple formulations, differences among groups were analyzed using one-way analysis of variance (ANOVA), followed by Tukey’s honestly significant difference (HSD) test for multiple comparisons. For PhyA concentration experiments, the effects of formulation (free PhyA versus ternary complex), PhyA concentration level (high, medium, and low), and their interaction were evaluated using ordinary two-way ANOVA. Pairwise comparisons between free PhyA and the ternary complex within each PhyA concentration level were performed using Šídák’s multiple-comparisons test. Statistical analyses were performed using GraphPad Prism 10 and JMP Pro 16, with statistical significance defined as p < 0.05.

## 3. Results and Discussion

### 3.1. Complex Formation

The formation of the ternary complexes was driven by electrostatic differences between the macromolecules at different pH levels. At pH 3, PhyA and chitosan (CS) had positive zeta potentials of +8 mV and +48 mV, respectively, while LMP had a negative zeta potential of −16 mV **(Figure 1a)**. At pH 7, the zeta potential of PhyA shifted to −16 mV, but CS remained positive at +13 mV, and LMP had a strongly negative potential of −43 mV. These charge differences support electrostatic association between PhyA, CS, and LMP during complex formation. Previous work has also reported that electrostatic interactions and hydrogen bonding are major driving forces for binary phytase–chitosan coacervation (Khongkomolsakul, Buathong, et al., 2025). LMP-containing delivery systems have also demonstrated improved thermal stability and sustained gastrointestinal release of encapsulated compounds (Chen et al., 2024). The binary CS–PhyA complex was therefore first formed through pH shifting, changing the pH from 2 to 7 to form the complex, followed by incorporation of negatively charged LMP at pH 7 to form the ternary coacervate.

**Figure 1.**
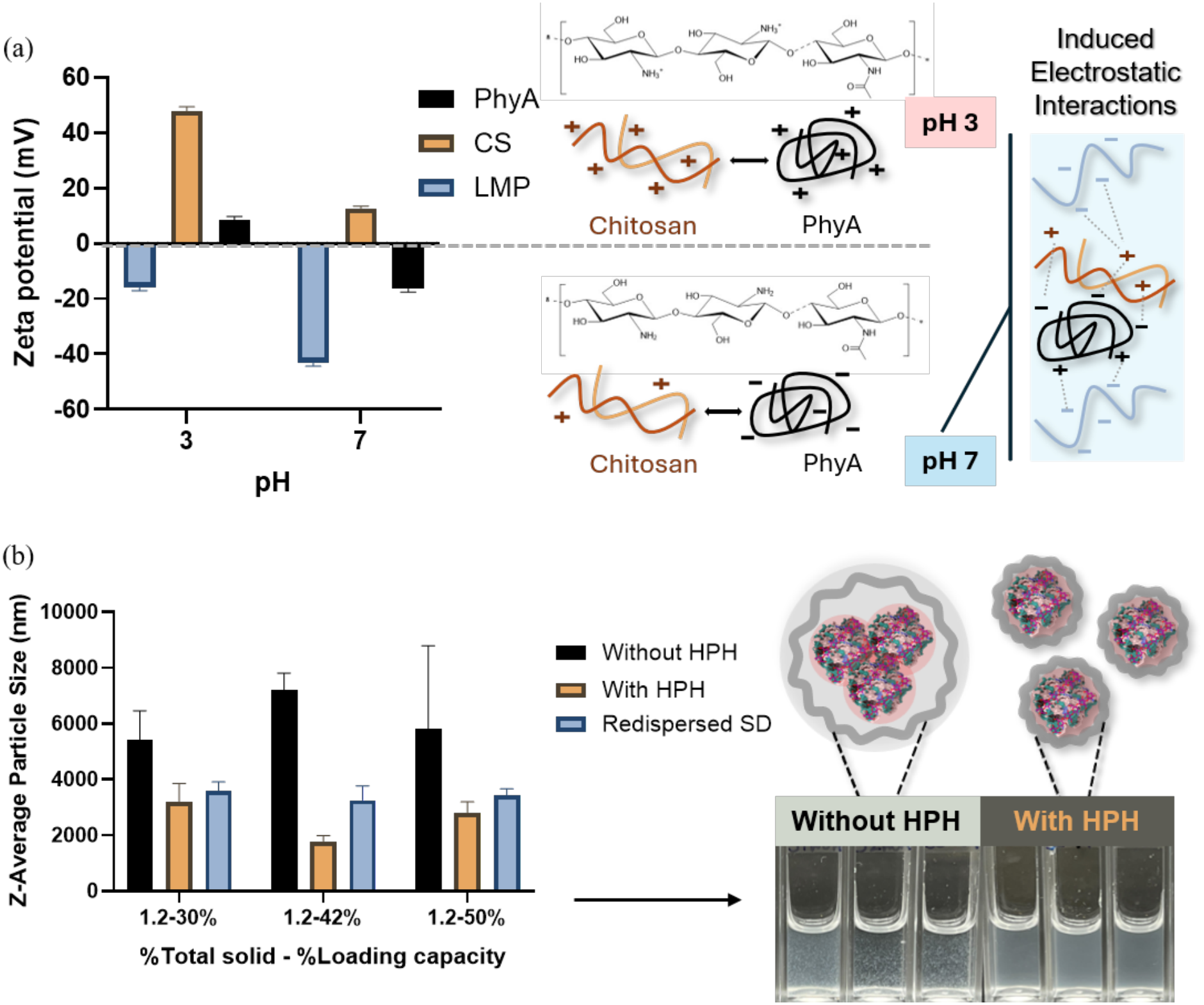
(a) Zeta potential of PhyA, CS, and LMP at pH 3 and 7 with proposed interaction, (b) particle size of ternary complex with and without HPH, and after dispersion in DI water, and (c) optical images of ternary complex with and without HPH

Particle size (Z-average diameter) of the ternary complexes was measured using a Zetasizer; optimally we would like the particle size to be lower than 3000 nm to allow the solution to be properly spray-dried. The particle size was reduced after HPH treatment **(Figure 1b)**. Complexes without HPH had large average particle sizes (∼5000–7000 nm), indicating aggregation and less stable complexes. In contrast, complexes treated with HPH showed markedly reduced particle sizes (∼1000–3000 nm), indicating efficient disruption of aggregates and a more uniform particle distribution. After spray drying (SD) and redispersion in deionized water, the particle sizes remained relatively small (∼1500–2500 nm). Samples without HPH appeared visibly cloudy, suggesting the presence of large, and aggregation (**Figure 1b**), whereas samples subjected to HPH treatment were more homogeneous with no sediment at the bottom **(Figure 1c)**. Together, these findings indicate that HPH controlled aggregation before spray drying, while the relatively stable particle size after redispersion suggests that the resulting structure was maintained during dehydration and reconstitution.

### 3.2. Complex Optimization

The yield of the ternary complex after spray drying was significantly affected by total solids content and loading capacity **(Figure 2a)** (p < 0.05). At 1.2% total solids, the yield remained relatively low, ranging from approximately 18–27% across theoretical PhyA loading capacities of 30–50%. Increasing the total solids content to 2.4% increased the yield to approximately 40–46%, with no significant differences among the 2.4–30%, 2.4–42%, and 2.4– 50% formulations (p > 0.05). Similar yields were observed for the 2.6–40% and 3.0–70% formulations, with the yield beginning to plateau at the highest solids content. Insufficient solid concentration can limit powder recovery, whereas increasing solid concentrations often provide diminishing improvement once drying performance becomes limited by other formulation and processing factors (Corrêa-Filho et al., 2019).

**Figure 2.**
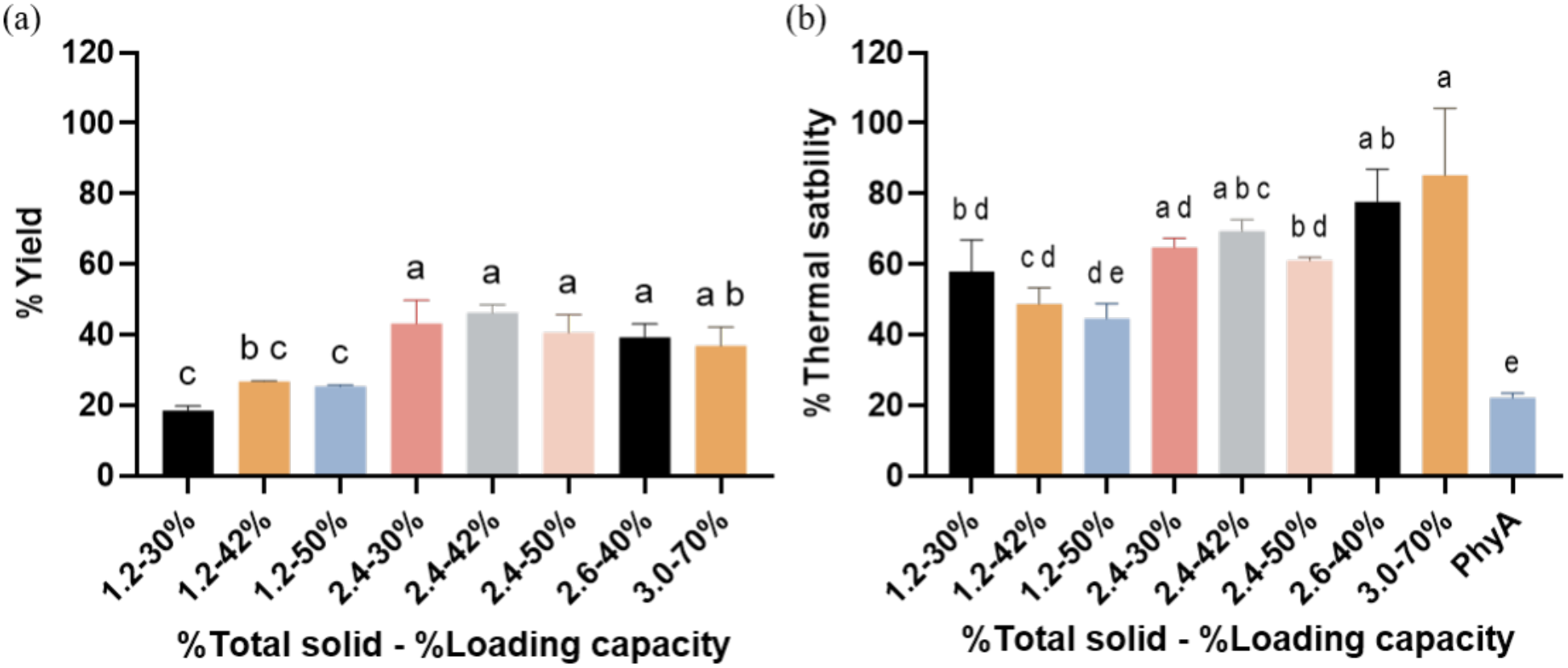
(a) Spray-drying yield and (b) thermal stability of free PhyA and ternary complexes at different total solids contents and PhyA loading capacities (p < 0.05).

Thermal stability, evaluated as residual PhyA activity after heat treatment, was significantly affected by formulation **(Figure 2b)** (p < 0.05). Free PhyA exhibited the lowest thermal stability with a PhyA activity of 22%. At 1.2% total solids, thermal stability decreased from approximately 57% to 44% as theoretical PhyA loading increased from 30% to 50%. Increasing the total solids content generally improved thermal stability, with the 2.4% formulations retaining approximately 60–69% activity. For the 2.6–40% and 3.0–70% formulations, PhyA activity was retained at approximately 77% and 86%, respectively. These results are consistent with previous studies demonstrating that immobilization can substantially improve phytase resistance to heat (Khongkomolsakul et al., 2025; L. Yang et al., 2024). Alginate-based encapsulation also increased enzyme thermal stability from approximately 20% unencapsulated to 79% with alginate protection (Weng et al., 2023). Although direct numerical comparisons cannot be easily made due to differences in formulation and heating conditions, collectively they support the protective role of polysaccharide-based immobilization against thermal inactivation.

In our work, the 3.0–70% formulation exhibited the highest thermal stability, but its yield was not significantly different from that of the 2.6–40% formulation (p-value = 0.78). We therefore advanced the 2.6–40% formulation for further characterization and iron solubility studies because it provided both acceptable protection of enzyme activity and higher spray-drying yield at a substantially lower theoretical enzyme loading, reducing the amount of PhyA required for subsequent applications.

### 3.3. Ternary complex morphology

SEM and CLSM were used to evaluate the morphology and spatial distribution of the components within the HPH and spray-dried ternary complex. SEM images of the ternary complexes showed irregular, collapsed microparticle morphologies with pronounced surface concavities and wrinkles **(Figure 3a,b)**. The particles were approximately 1–5 µm in size. Similar concave and wrinkled surfaces have commonly been observed in spray-dried microcapsules and are generally associated with rapid moisture evaporation and particle shrinkage during drying (Gharsallaoui et al., 2007). The observed morphology is consistent with the rapid dehydration occurring during spray drying.

**Figure 3.**
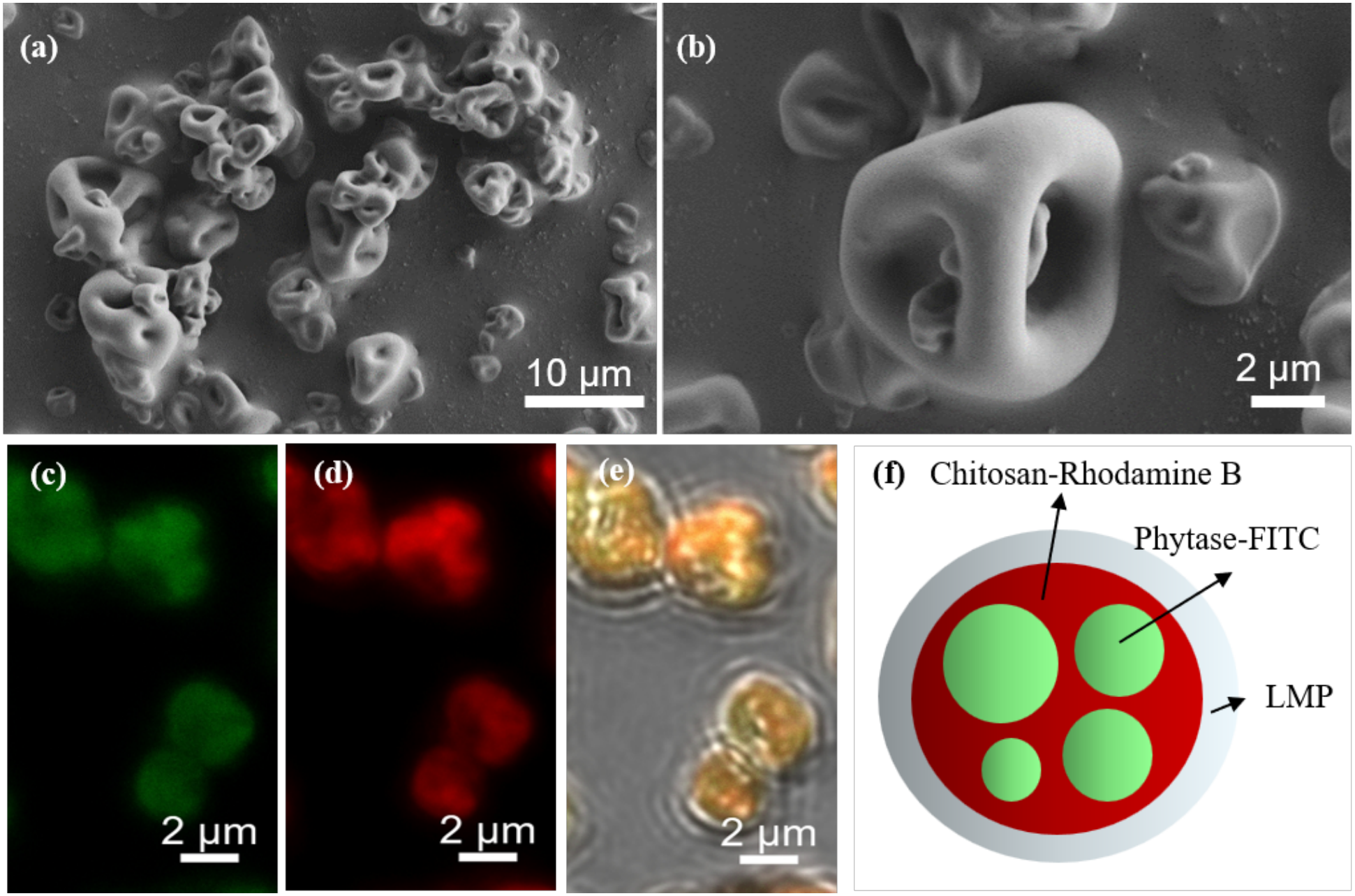
(a) SEM images of the ternary complex with 10 µm scale bar and (b) SEM image of the ternary complex with 2 µm scale bar; confocal laser scanning microscopy (CLSM) planar images of (c) FITC-labeled PhyA shown in green, (d) Rhodamine B-labeled chitosan shown in red, (e) the merged CLSM image with bright field, and (f) schematic showing the predicted structure of the complex.

Within the same particle regions, using CLSM, FITC-labeled PhyA was identified by its characteristic green fluorescence **(Figure 3c)**, as well as RITC-labeled chitosan by its red fluorescence **(Figure 3d)**. The merged fluorescence and bright-field image **(Figure 3e)** showed substantial spatial overlap between PhyA and chitosan, supporting their association within the ternary microparticles. The fluorescence appeared confined within the particle boundaries, suggesting successful incorporation of PhyA and chitosan into the spray-dried particle. These observations are consistent with a structured ternary system in which PhyA and chitosan are incorporated within an LMP-associated matrix (**Figure 3f**). Overall, the microscopy results support the successful formation of a micron-scale binary complex following spray drying. However, because LMP was not fluorescently labeled, the CLSM images alone cannot conclusively confirm its presence.

### 3.4. Enzyme stability and iron solubility after thermal treatment and in vitro digestion

The residual activity of phytase was influenced by both PhyA concentration and complex formation **(Figure 4a)**. At high PhyA concentration, the complex and free phytase retained approximately 88.6% and 82.1% relative activity, respectively, with no significant difference between the two treatments (p-value = 0.60). At the medium PhyA concentration, the ternary complex maintained approximately 92.9% relative activity, which was significantly higher than free phytase at approximately 43.7% (p < 0.0001). At the low PhyA concentration, the complex retained approximately 43.6% activity, while free phytase decreased further to approximately 24.8%, and these treatments were also significantly different (p < 0.05). Overall, complex formation was particularly effective in preserving phytase activity at the medium and low PhyA concentration levels.

**Figure 4.**
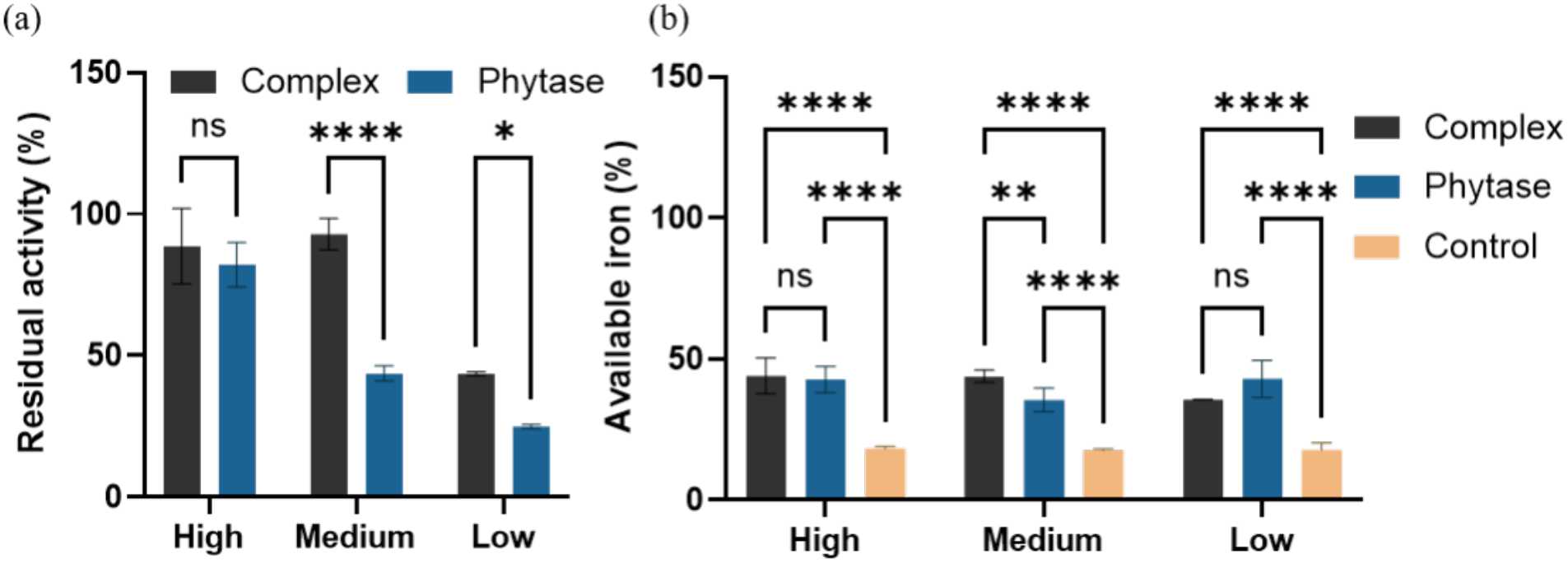
(a) Relative phytase activity of ternary complexes and free phytase after TSGS at high (10 mg complex/4 mg phytase per 10 mL), medium (5 mg complex/2 mg phytase per 10 mL), and low (2 mg complex/0.8 mg phytase per 10 mL) PhyA concentration levels and (b) Available Iron concentrations with ternary complexes or free phytase at the same PhyA concentration levels. Low PhyA concentration of iron solubility (n=2). Effects of formulation, PhyA concentration level, and their interaction were analyzed using ordinary two-way ANOVA, followed by adjusted pairwise comparisons between formulations within each PhyA concentration level. ns, not significant; *(p < 0.05); **(p < 0.01); ****(p < 0.0001).

The concentration of available iron after the addition of PhyA was evaluated as a functional outcome of retained PhyA activity following thermal treatment and simulated gastric digestion. That is, PhyA inhibits phytate’s ability to complex iron and the concentration of available iron that remained in the supernatant was a function of retained PhyA activity. At all three PhyA concentration levels, both free and encapsulated PhyA significantly increased iron solubility compared with the control without PhyA (*p* < 0.0001; **Figure 4b**). The control without phytase or complex showed the lowest available iron concentration at approximately 18.0%. At high PhyA concentration, the available iron concentration increased as the complex and free phytase to 44.0% and 42.6%, respectively, with no significant difference between the two treatments (p-value = 0.99). At the medium PhyA concentration, the available iron concentration was 43.9% for the complex, compared to free phytase where the available iron concentration was approximately 35.5% (p-value = 0.0074). This increase is consistent with the expected effect of phytate hydrolysis by PhyA on iron availability. In human studies, degradation of phytate in cereal porridges substantially increased iron absorption across several cereal matrices, demonstrating the importance of phytate as a determinant of iron availability (Hurrell et al., 2003). Although the present study measures available iron rather than iron absorption, the increase in available iron provides a functional outcome supporting the nutritional relevance of retained phytase activity at high and medium PhyA concentrations.

At the low PhyA concentration, a different trend was observed, where free phytase resulted in approximately 42.9% available iron, with no significant difference from the complex at approximately 35.6% (p-value = 0.33). This trend did not parallel the residual phytase activity. This finding indicates that residual phytase activity alone may not determine how much iron remains uncomplexed or available. One possible explanation is the interaction of Fe with the encapsulating polysaccharides. Chitosan has been reported to retain iron ions during simulated gastrointestinal digestion, while pectin can interact with Fe ions through its ionizable groups, with stronger pectin–cation interactions associated with reduced mineral bioaccessibility (Kyomugasho et al., 2017; Staffolo et al., 2011). Delayed PhyA release or reduced accessibility of phytate to the encapsulated enzyme may also contribute to the lower concentration of available iron. Among the tested conditions, the medium PhyA concentration of the ternary complex provided the most favorable balance between retained phytase activity and iron solubility.

### 3.5. PhyA secondary structure and SDS-PAGE

The secondary structure and molecular integrity were evaluated using CD and SDS-PAGE under heat and gastric conditions to investigate the effect of encapsulation on structural integrity. CD spectra indicated noticeable structural differences among treatments. Native PhyA displayed prominent negative ellipticity minima near 208 nm and 222 nm, indicative of appreciable α-helical structure **(Figure 5a)**. Upon TS and TSGS treatment, free PhyA exhibited a considerable loss of ellipticity, whereas the ternary complex showed smaller spectral changes. Changes in the CD signal around 208–222 nm are commonly used to monitor thermal disruption of phytase secondary structure, and previous work has similarly demonstrated loss of organized secondary structure during phytase heating (Tu et al., 2024). Quantitative secondary structure analysis further confirmed structural preservation within the ternary complex **(Figure 5b)**. Native PhyA initially contained approximately 24% α-helices, 27% β-sheets, and 48% random coils. The α-helix content of free PhyA decreased to approximately 12% after TS and 5% after TSGS. In contrast, the ternary complex maintained an α-helix content of approximately 24% after TS and 12% after TSGS. The greater retention of α-helical structure observed for the ternary complex supports the activity results, suggesting that complexation reduced heat- and gastric-induced structural disruption of PhyA.

**Figure 5.**
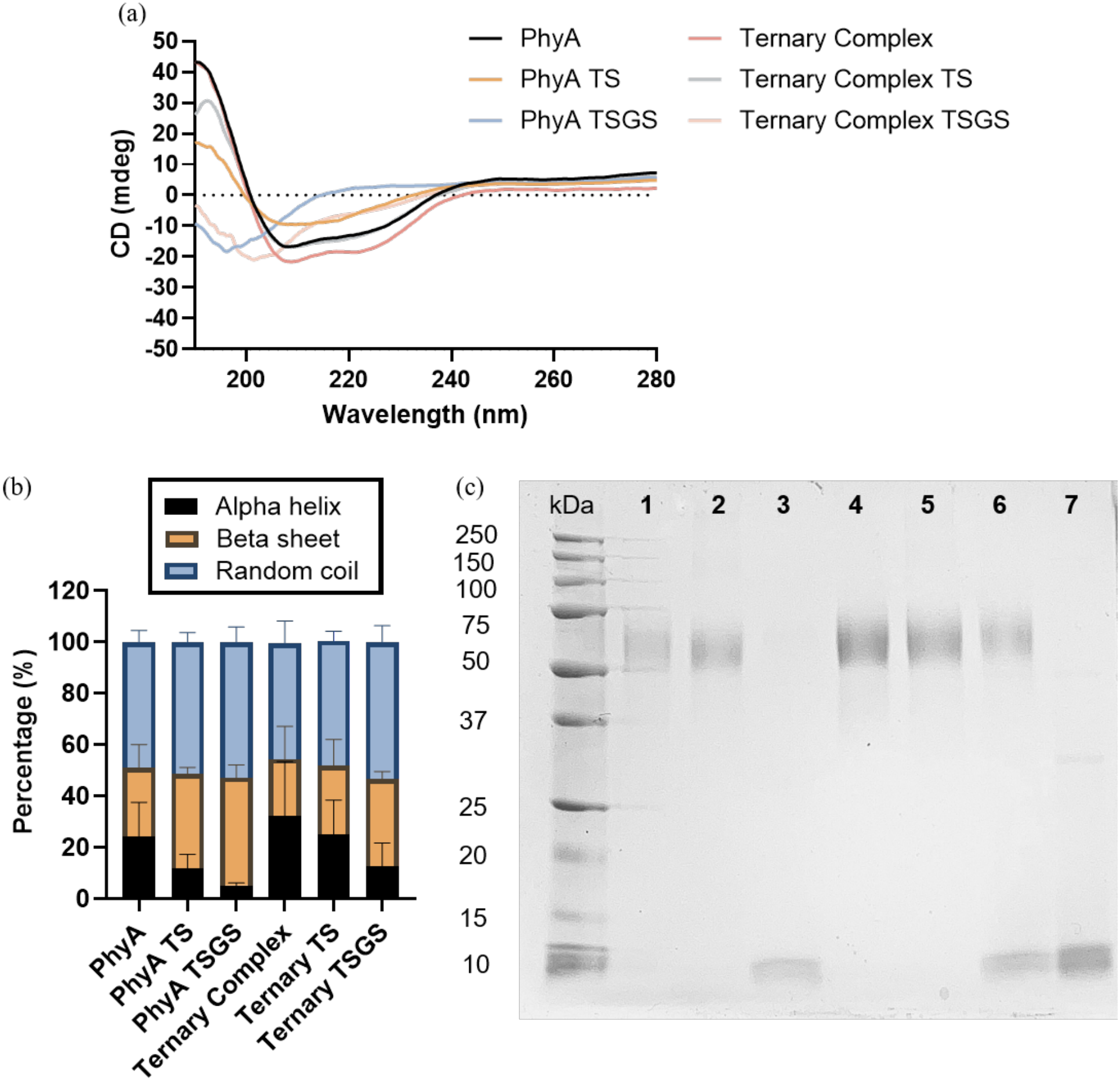
(a) Circular dichroism spectrum, (b) secondary structure composition (%), and (c) SDS-PAGE analysis of PhyA (1), PhyA-TS (2), PhyA-TSGS (3), ternary complex (4), ternary complex-TS (5), ternary complex-TSGS (6), and pepsin-only control (7).

SDS-PAGE provided complementary evidence of molecular integrity **(Figure 5c)**. Free PhyA (lane 1) displayed a clear band at approximately 50–75 kDa. Thermally treated PhyA (lane 2) showed a slightly weaker band within the same molecular-weight range. Following TSGS treatment, the characteristic PhyA band at approximately 50–75 kDa was no longer visible in lane 3, indicating substantial loss of intact PhyA. In contrast, the ternary complex retained a visible band in the same molecular-weight region after TSGS, supporting improved preservation of PhyA molecular integrity. Similar protective effects have been reported for lactoferrin, where ternary complexation with low-methoxyl pectin and chitosan enhanced its resistance to pepsin-mediated hydrolysis under simulated gastric conditions (Lin et al., 2023; Niu et al., 2019). The polysaccharide matrix may similarly protect PhyA by restricting pepsin accessibility, thereby reducing proteolytic degradation during gastric digestion. A low-molecular-weight band near 10 kDa was observed in PhyA after TSGS, the ternary complex after TSGS, and the pepsin-only control, indicating that this band cannot be uniquely attributed to PhyA degradation products. Because a similar band was present in the pepsin-only control, it may represent pepsin-derived or autolytic fragments, while in the TSGS-treated PhyA samples partially degraded PhyA fragments may also migrate in the same molecular-weight region. Taken together, the residual activity, CD, and SDS-PAGE results provide complementary evidence that the ternary complex improved preservation of PhyA during TSGS.

### 3.6. Intrinsic fluorescence of PhyA

The structural integrity of phytase after treatment was probed using intrinsic fluorescence to analyze the changes in protein folding and conformational structure. Untreated PhyA exhibited a characteristic intrinsic fluorescence emission peak around 324 nm, primarily attributed to the presence of tryptophan residues, indicating its native folded state **(Figure 6a)**. Following thermal treatment (PhyA TS), the emission maximum shifted toward approximately 332 nm, suggesting partial unfolding and increased solvent exposure of tryptophan residues. Previous fluorescence studies of thermally treated phytase similarly reported a red shift at elevated temperatures, consistent with temperature-induced conformational changes and increased exposure of aromatic residues to the surrounding solvent (Wang et al., 2004). In contrast, the ternary complex showed only a minimal spectral shift after heat treatment (ternary complex TS), consistent with improved preservation of PhyA’s native conformation.

**Figure 6.**
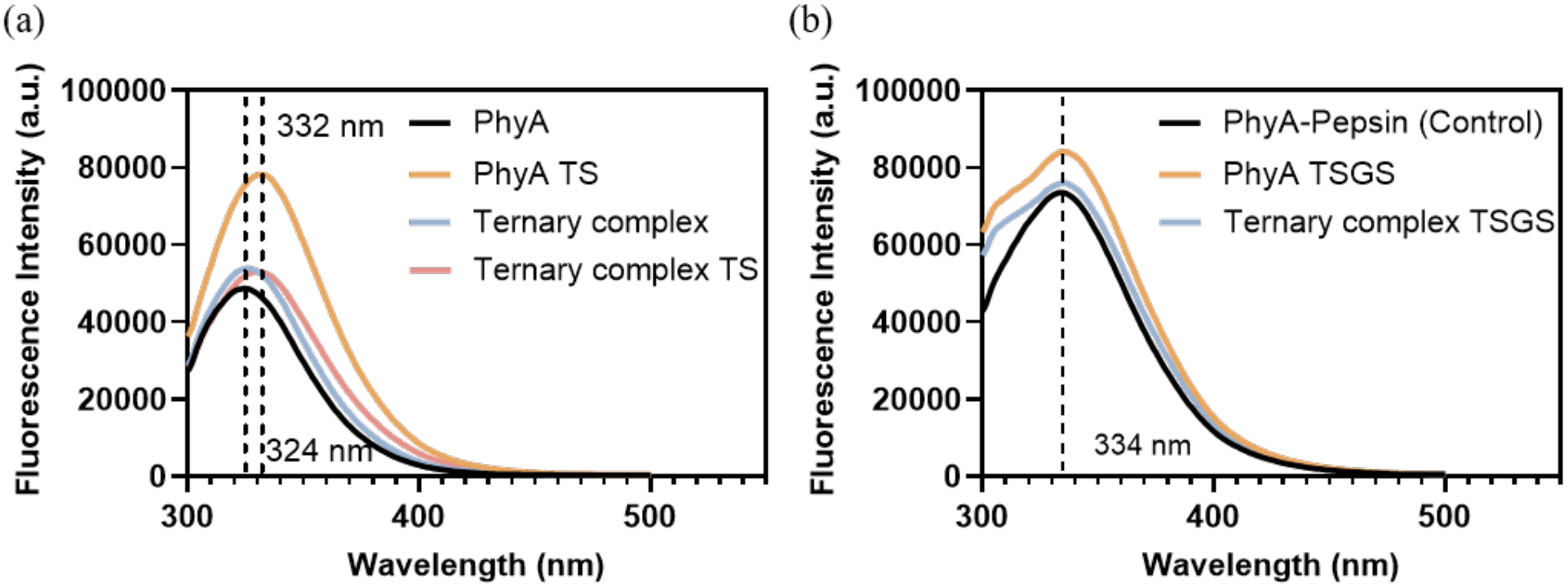
Intrinsic fluorescence spectra of (a) free PhyA and the ternary complex before and after heat treatment and (b) a direct mixture of PhyA and pepsin (control), free PhyA after TSGS, and the ternary complex after TSGS.

The PhyA–Pepsin control exhibited fluorescence emission similar to that of TSGS-treated free PhyA, peaking at approximately 334 nm **(Figure 6b)**, indicating that the contribution of pepsin must be considered when interpreting spectra after simulated gastric digestion. Therefore, direct comparison with untreated PhyA alone is limited. Under the same TSGS conditions, however, the ternary complex showed less pronounced spectral alteration than free PhyA. Together with the CD and SDS-PAGE results, these findings provide complementary evidence that the ternary complex reduced structural alteration of PhyA during combined thermal and gastric stress.

## 4. Conclusions

A CS-PhyA-LMP ternary complex was successfully developed through pH shifting, electrostatic complexation, high-pressure homogenization, and spray drying to improve PhyA stability. HPH effectively reduced particle size and aggregation, while total solids content and initial PhyA loading influenced spray-drying yield and thermal protection. Following thermal and simulated gastric treatments, the protective effect of the ternary complex was PhyA concentration-dependent. At the medium PhyA concentration, encapsulated PhyA retained approximately 93% relative activity compared with 44% for free PhyA. This improved enzyme stability was accompanied by higher iron solubility, reaching approximately 44% compared with 36% for free PhyA and 18% for the no-phytase control. SEM and CLSM supported the formation of micron-scale spray-dried complexes and the incorporation of PhyA and chitosan within the particles. CD, SDS-PAGE, and intrinsic fluorescence analyses further indicated that the ternary complex reduced structural changes and loss of PhyA integrity following thermal and gastric treatments. Overall, these findings demonstrate that the PhyA–CS–LMP ternary complex provides a promising and scalable strategy for preserving phytase functionality during food processing and digestion, with potential to improve iron solubility in phytate-rich food systems. Future studies should evaluate more diverse phytate-rich matrices such as brown rice and wheat under industrially relevant processing such as extrusion and retort processing. Further studies are needed to evaluate whether the improvement in iron solubility translates to an increase in iron absorption in vivo.

## Supplementary Information

The raw data associated with the figures in this manuscript can be found here: https://doi.org/10.5281/zenodo.25104062.

## Author credit statement

**Waritsara Khongkomolsakul:** Conceptualization, investigation, data acquisition, formal analysis, visualization, writing the original draft, reviewing, and editing. **Seline Camarena Arguelles:** Data acquisition (Iron solubility), formal analysis, writing the original draft, reviewing, and editing. **Eunhye Yang:** Writing, reviewing, and editing. **Peilong Li:** Data acquisition (SEM and CLSM). **Annika Madler:** Writing and editing. **Nicole Stoffel:** Writing, reviewing, and editing. **Michael Bruce Zimmermann:** Supervision, writing, reviewing, and editing. **Alireza Abbaspourrad:** Project conceptualization and administration, supervision, funding acquisition, writing, reviewing, and editing.

## Generative AI Statement

The authors certify that generative AI was not used in preparing this article. Non-generative AI, such as spelling and grammar checkers in Office 365 and Google Docs, and citation management Generative AI Statement. The authors certify that generative AI was not used in preparing this article. Non-generative AI, such as spelling and grammar checkers in Office 365 and Google Docs, and citation management software, was used. All instances when non-generative AI was used were reviewed by the authors and editors.

## Acknowledgments

This research was supported by the Nutrition Research and Development Program (INV-043930), sponsored by the Bill & Melinda Gates Foundation in Washington, US. The electron microscopy facility at the Cornell Center for Materials Research (CCMR) was used, which was funded by the National Science Foundation’s Materials Research Science and Engineering Centers (MRSEC) program (DMR-1719875). CLSM imaging data were obtained through the Cornell University Biotechnology Resource Center (RRID: SCR_021741), with funding from NIH S10RR025502. The authors would also like to thank the protein subgroup members, advisor, and editor, including Eunhye, Yunan, Claire, Lixin, Jieying, Annika, Eunwoo, Xiergai, Dr. Ali, and Kelley, for their incredible support and feedback.

